# Mechanical Overload of Articular Cartilage Induces Rate-Dependent and Spatially Inhomogeneous Collagen Denaturation

**DOI:** 10.64898/2026.12.26.776866

**Authors:** Christopher A. Young, Luke T. Hudson, Steve A. Maas, Jeffrey A. Weiss, S. Michael Yu

## Abstract

Traumatic mechanical overload of articular cartilage frequently causes damage to cells and extracellular matrix, including its collagen scaffolds. Currently, we have limited understanding of how mechanical loading alters the molecular structure of collagen, a major load-bearing component of cartilage. Collagen hybridizing peptides (CHPs), which selectively bind to unfolded collagen strands, have previously been used as fluorescent probes to detect and quantify collagen denaturation. Here, we present an experimental and computational study of collagen denaturation and its spatial patterns in articular cartilage after compressive loading. Osteochondral plugs were subjected to indentation loading to 50% cartilage thickness at three loading rates (0.002, 0.02, and 0.2 mm/s). We quantified collagen denaturation using a CHP microplate assay and mapped its spatial distribution using CHP histology. We developed a new constitutive model to simulate damage in collagen fibril distributions and implemented the model in FEBio for finite element (FE) analysis. We simulated the experimental loading conditions and subsequent collagen damage. Faster loading resulted in higher peak compressive forces, greater collagen denaturation, and more frequent surface fissuring. Zonal analysis of CHP-stained sections showed that collagen denaturation was greatest in the superficial zone and extended into the middle zone as loading rate increased. FE simulations reproduced the experimental force–time response and, at the fastest loading rate, revealed regions of high fibril damage coinciding with areas of strong CHP signal. Together, CHP imaging and FE modeling offer complementary tools for understanding how acute mechanical overload initiates collagen damage in cartilage.

**Statement of Significance:** Traumatic overload of articular cartilage contributes to post-traumatic osteoarthritis, yet how tissue-level loading changes the structure of collagen, a primary component of cartilage, remains poorly understood. Using collagen hybridizing peptides (CHPs), which bind only to unfolded collagen chains, together with finite element (FE) modeling, we show that collagen denaturation increases dramatically with loading rate and, under rapid loading conditions, is concentrated in the superficial and middle zones. CHP histology and FE simulations showed qualitatively similar spatial damage patterns under rapid loading conditions. This work establishes a framework for linking mechanical stress to molecular matrix damage in cartilage and introduces a new constitutive model and FEBio plugin that models progressive collagen fiber damage in load-bearing tissues.

## 1 Introduction

Articular cartilage is a specialized connective tissue that enables nearly frictionless joint movement while supporting high mechanical loads [1–3]. This function is made possible by the hierarchical organization of extracellular matrix (ECM) molecules and their depth-dependent zonal architecture. Articular cartilage ECM is primarily composed of fibrous type II collagen and proteoglycans [1, 4]. Collagen fibrils only resist load in tension, and the spatial orientation of fibril alignment is optimized to resist compressive and shear loads applied at the articular surface. The superficial zone consists of densely packed collagen fibrils aligned tangent to the articular surface, which confer tensile and shear resistance to the surface. The middle zone exhibits a random fibril orientation, ensuring that some collagen fibrils are always in tension, providing isotropic mechanical support during loading. Fibrils in the deep zone are aligned perpendicular to the surface to resist shear stresses at the osteochondral junction [1–3]. The negatively charged proteoglycans of the ECM, whose content increases with depth from the articular surface, draw water into the tissue and generate an osmotic swelling pressure that is restrained by the collagen network, which helps maintain tissue hydration and interstitial fluid pressurization during joint loading [5–7].

While articular cartilage is resilient, mechanical overload can disrupt its hierarchical ECM organization, particularly by damaging the collagen network, and contributing to the onset of joint diseases such as osteoarthritis [8–13]. In vitro impact models have been widely used to study how mechanical overload alters cartilage structure. Following compressive loading of cartilage plugs (both single impact and cyclic fatigue loading), there is immediate molecular-level damage to the type II collagen network, including triple helix unfolding, followed by progressive loss of proteoglycans and degradation of the denatured collagen [14–16]. Hamada and coworkers showed that collagen loss continued to increase up to 12 days after the initial impact [14]. In addition to collagen depletion, previous studies using col2-3/4m antibodies found that cyclic compression caused collagen denaturation, which was exacerbated when proteoglycans were depleted [10, 17, 18]. Hu and coworkers reported that under excessive mechanical compression, collagen fibrils realign, particularly within the randomly oriented middle zone [19, 20]. Despite these findings, quantitative measurements of collagen triple helix unfolding in overloaded cartilage remain limited. In particular, the spatial distribution of molecular-level collagen damage across different cartilage zones has not been fully characterized [14, 15, 21, 22]. Collagen must remain in its triple-helical state to properly provide tensile support and maintain critical interactions with chondrocyte receptors. Its denaturation (i.e. loss of triple-helical structure) weakens mechanical integrity and disrupts cell-matrix signaling [8, 23–25]. Understanding how mechanical overload unfolds the collagen triple helix is key to uncovering the mechanisms of material damage and failure in articular cartilage, assessing the injury risk of different loading scenarios, and explaining how such damage sets cartilage degeneration in motion.

Molecular-level collagen denaturation can now be detected and quantified directly using collagen hybridizing peptides (CHPs). CHPs are short synthetic peptides with a strong propensity to fold into a triple helix, the defining structural motif of collagen. When the collagen triple helix unfolds, CHPs hybridize with the exposed single chains, forming a triple-helical hybrid stabilized by inter-strand hydrogen bonds [26–28]. This binding is highly specific: CHPs have almost no affinity for intact collagen and show minimal nonspecific binding in aqueous conditions [29]. CHPs have been applied across a range of contexts in which collagen unfolds, including thermal denaturation, detergent treatment for decellularization, proteolysis, mechanical loading, and several pathological conditions (e.g. fibrosis, arthritis) in which collagen damage persists [9, 10, 30–37]. Because fluorescently labeled CHPs can both visualize and quantify unfolded collagen chains, they are well-suited to investigate how compressive overload alters the molecular structure of collagen in articular cartilage.

Finite element (FE) modeling is a powerful tool for predicting how loads are distributed within tissues and has been widely used to study cartilage mechanics [38–40]. Fibril-reinforced poroelastic and biphasic models, which represent the collagen network with a few discrete fibril directions or with a continuous distribution of fiber orientations, capture the depth-dependent collagen architecture and the rate-dependent sharing of load between the interstitial fluid and the collagen network [41–44]. However, most cartilage models assume an intact collagen network or represent damage only in simplified forms. Models that predict collagen damage either identify regions where fibril strains or stresses exceed a threshold, or progressively soften the fibril network, represented by a small number of discrete fibril directions, once such a threshold is exceeded [18, 44–46]. These models indicate that the loading rate can change where collagen is damaged, consistent with indentation experiments in which slow loading damaged mainly superficial collagen whereas fast loading damaged collagen deeper within the tissue [44, 47]. FEBio provides a general continuum damage framework based on constrained reactive mixtures [48, 49], but in this framework, direction-dependent damage requires discrete fiber bundles, each treated as a separate constituent, so damage cannot vary with fiber orientation when the collagen network is represented by a continuous fiber distribution [50]. This is a key limitation for modeling collagen damage, because compressive loading stretches only the fibers aligned with the local tensile strains, and collagen fibrils denature once they are stretched beyond their yield point [33, 36, 51]. Fiber-level damage formulations based on statistical distributions of fiber properties or orientations have been developed for other fibrous soft tissues [52, 53], but to our knowledge they have not been applied to biphasic models of cartilage, and FE predictions of collagen damage in cartilage have not been compared with direct measurements of molecular-level collagen denaturation.

In this study, we integrated CHP-based imaging of collagen denaturation with FE modeling to address two questions: where within articular cartilage collagen unfolds under compressive overload, and how the extent of this damage depends on loading rate. Using a CHP microplate assay in combination with histological imaging, we quantified the extent of collagen denaturation and mapped its spatial distribution across the zonal architecture [34]. To relate molecular damage to tissue-level mechanics, we developed a constitutive model in which damage accumulates independently along each fiber direction of a continuous fiber distribution, and implemented it as a new FEBio plugin [49, 54, 55]. We found that collagen denaturation is highly rate-dependent, increasing with the rate of compressive loading, and most pronounced in the superficial zone; FE simulations reproduced the increase in collagen fiber damage with loading rate. Together, these findings link tissue-level loading to molecular collagen failure, with implications for injury assessment, tissue repair strategies, and engineered cartilage substitutes.

## 2 Methods

### 2.1 Peptide Synthesis

Carboxyfluorescein-labeled CHPs [CF-CHP; CF-(G)₃-(GPO)₉] and a scrambled control peptide [CF-(G)₃-PGOGPGPOPOGOGOPPGOOPGGOOPPG] were synthesized on Rink Amide Octagel Resin using standard Fmoc-mediated solid-phase peptide synthesis [56]. The N-terminus was labeled on-resin with 5(6)-carboxyfluorescein (10 eq) using PyAOP (10 eq) and DIEA (20 eq) [29]. Peptides were cleaved with TFA/triisopropylsilane/water (95:2.5:2.5), precipitated in cold diethyl ether, and purified by reverse-phase HPLC as previously reported [29]. Molecular weights were confirmed by Q-TOF mass spectrometry (Bruker, Billerica, MA, USA).

### 2.2 Osteochondral Plug Harvesting

Fresh bovine knee joints from 18-month-old cattle (Animal Technologies, Tyler, TX, USA) were dissected and disarticulated. Osteochondral plugs (14 mm diameter) were harvested from smooth, white, undamaged regions of the femoral condyle using a trephine drill bit. The subchondral bone was trimmed with a microtome until 1 mm of bone remained, with the trimming plane parallel to the articular surface. Harvested osteochondral plugs were rinsed and frozen at - 20 °C in 1×PBS until further use.

### 2.3 Osteochondral Plug Indentation

Osteochondral plugs (n = 14 per group) were adhered to a metal block using a cyanoacrylate adhesive (Fig. 1A). The block was secured to a 220 N load cell and attached to an Electroforce 3330-AT Series II mechanical tester (TA Instruments, Eden Prairie, MN, USA). Cartilage thickness was measured using digital calipers at four equidistant points along the perimeter of the plug, and the average thickness was used to define indentation depth. Osteochondral plugs were submerged in 1×PBS and allowed to rehydrate for 15 min. Samples were preloaded to 0.25 N with a 2 mm radius hemispherical indenter to ensure consistent tip-sample contact. Immediately after applying the preload, the plugs were indented to 50% of the cartilage thickness at a rate of either 0.002 mm/s, 0.02 mm/s, or 0.2 mm/s [17, 18]. The indenter was held at 50% cartilage thickness for 2 min to allow stress relaxation before it was lifted at the same rate as indentation. This corresponded to average test durations of 741±99, 185±14, and 126±1 sec, respectively.

**Figure 1:**
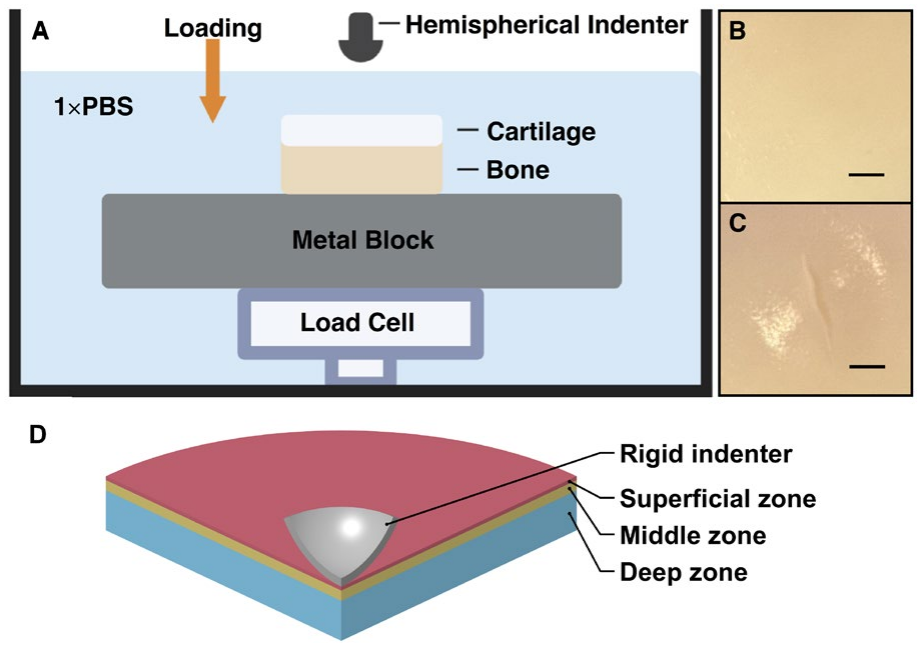
Schematics of the experimental setup for cartilage indentation (A), light micrographs of the articular surface before (B) and after (C) indentation at the 0.2 mm/s loading rate, showing visible surface indentation and fissuring. Quarter-symmetry finite element model of the indentation test (D), showing the superficial, middle, and deep cartilage zones and the rigid hemispherical indenter. Scale bar (B, C): 0.5 mm.

### 2.4 CHP Microplate Assay

The amount of denatured collagen in each sample was determined using our previously developed CHP microplate assay [34]. A 4 mm × 4 mm region of cartilage surrounding the indentation site was cut from the subchondral bone with a scalpel. The wet weight of each sample was recorded. CF-CHP stock solution (200 μM) in 1×PBS was heated to 80 °C for 10 min, then quenched on ice for 15 sec. Immediately after quenching, 37.5 μL of the CF-CHP stock solution was added to a cartilage sample in 462.5 μL of 1×PBS, yielding a final CF-CHP concentration of 15 μM. Cartilage samples (n = 8 per group) were incubated in this solution at 4 °C for 24 hr with gentle mixing, followed by washing (5 times) with 1 mL of 1×PBS for 30 min to remove unbound peptide. After washing, plugs were blotted dry with a Kimwipe and placed in a 500 μL solution of 1 mg/mL proteinase K at 60 °C for 4 hr to digest the sample. Digested samples were centrifuged at 3,000 rpm for 2 min, and 200 μL aliquots of the supernatant were pipetted in duplicate into a 96-well microplate [34]. Fluorescence was measured (485 nm excitation and 525 nm emission) using a SpectraMax M2e microplate reader (Molecular Devices, San Jose, CA, USA). The mean fluorescence of duplicate wells was divided by the sample’s wet mass to obtain a mass-averaged fluorescence; this was normalized by the mass-averaged fluorescence of heat-denatured cartilage sample to give a percent denatured collagen. Heat-denatured cartilage plugs were not indented; instead, they were placed in a solution of 80 °C 1×PBS for 5 min prior to CF-CHP incubation.

### 2.5 CHP Histology

The spatial distribution of collagen denaturation induced by indentation was determined by examining sections of overloaded cartilage stained with CHP. Osteochondral plugs (n = 6 per group) were fixed in 4% paraformaldehyde in 1×PBS at 4 °C for 48 hr with gentle agitation, and cryoprotected by sequential incubation in 5%, 15%, and 30% (w/v) sucrose in 1×PBS for 12 hr each at 4 °C. After fixation and cryoprotection, plugs were embedded in Optimal Cutting Temperature (OCT) compound and flash frozen. Tissue sections (12 μm thick) were cut using a CM1860 Leica Cryostat (Leica Biosystems, Deer Park, IL, USA) and mounted onto glass slides, followed by a 5 min wash in 1×PBS to remove residual OCT before staining. CF-CHPs and scrambled control peptides were prepared at 20 μM in 1×PBS, heated to 80 °C for 10 min, and quenched on ice for 45 sec before immediate application onto the tissue section. Sections were incubated in the peptide solutions at 4 °C for at least 12 hr. For positive controls, sections were heated in an IHC-Tek tissue steamer (IHC World LLC, Ellicott City, MD, USA) for 5 min to denature all collagen in the tissue before CHP staining [57]. After staining, the slides were washed 3 times, each for 5 min, in 1×PBS to remove unbound CHPs, and coverslips were mounted. Images were captured on an Evos FL Auto Microscope (ThermoFisher Scientific, Waltham, MA, USA) using identical camera settings for all samples. In ImageJ, histological images were segmented into zones by thickness (superficial: 0-7.2%, middle: 7.2-26.2%, deep: 26.2-100%) corresponding to the mean zonal cartilage depth found in another study [49, 58]. For each zone, the percent increase in fluorescence was calculated as the ratio of the mean intensity in the indented region to that in the same zone of adjacent unindented cartilage, minus one, multiplied by 100.

#### 2.6.1 Finite Element Model

All FE analyses were performed with FEBio and FEBio Studio [59]. A quarter-symmetry FE model was constructed to simulate the mechanics of the indentation tests at the three different loading rates (Fig. 1D). The diameter of the cartilage plug was selected to match the diameter of the trephine bit used to harvest samples (14 mm), while the thickness was selected to match the mean thickness across all samples within each strain regime (0.002 mm/s – 1.24 mm; 0.02 mm/s – 1.29 mm; 0.2 mm/s – 1.29 mm). The finite element mesh of the cartilage plug was divided into three layers, with the divisions positioned to correspond to the mean percent of cartilage depth as mentioned above in Section 2.5 [49]. The finite element mesh was zoned so that elements were smaller toward the articular surface to capture the high fluid pressure gradient near the surface. The indenter was represented as a rigid body. A mesh convergence study was performed using the loading, hold, and unloading times with the fastest loading rate conditions. The model was considered converged when the difference in the indenter Z-force was less than 1% in consecutively remeshed models without damage, resulting in 5760 elements.

#### 2.6.2 Constitutive Models

Articular cartilage was represented as an anisotropic biphasic material. Thus, the total stress ***T*** is the sum of the fluid pressure term and an effective stress ***T****_e_*:

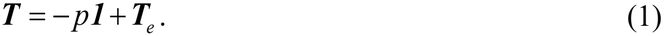

The solid phase of articular cartilage was represented as a solid mixture of a compressible neo-Hookean matrix with stress ***T****_m_* in parallel with a continuous ellipsoidal fiber distribution in FEBio [60, 61], with stress ***T****_f_*, as per our previous publication [62]:

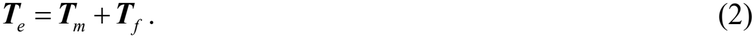

Here the term “fiber” is general, and in the context of the simulations herein, refers to a direction in the collagen fibril orientation density function at a point in the material. The Cauchy stress for the compressible neo-Hookean material is:

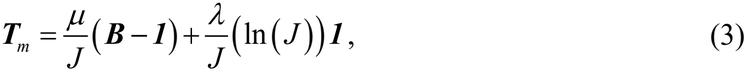

where ***B*** = ***FF*** *^T^*, ***F*** is the deformation gradient, ***J*** = det (***F***), and *λ* and *µ* are the Lamé coefficients, which are related to the modulus *E* and Poisson’s ratio *ν*:

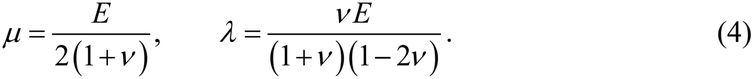

The Cauchy stress for the ellipsoidal continuous fiber distribution is:

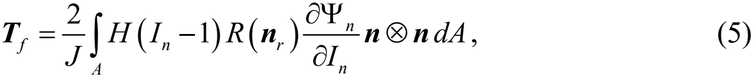

where ***n****_r_* is the unit vector along a fiber direction in the reference configuration, ***n*** is the corresponding vector in the deformed configuration, *I_n_* = ***n****_r_* · ***C*** · ***n****_r_* is the normal component of ***C*** = ***F*** *^T^ **F*** along ***n****_r_* (also the square of the stretch ratio along that direction, 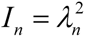), and *A* is the unit sphere over which integration is performed. Thus, ***n****_r_* spans all points on the unit sphere. In the integrand, *H* (·) is the Heaviside unit step function that filters for directions that are in tension, *R* (***n****_r_* ) is the orientation density function that specifies the density of collagen fibrils as a function of position on the surface of the unit sphere. In this case, *R* (***n****_r_* ) represents the surface of an ellipsoid. Ψ*_n_* is the strain energy density for fiber along direction *n* in the distribution. We used a power law [63]:

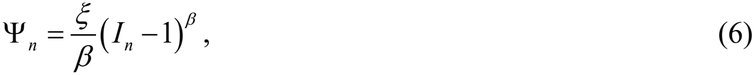

with *β* = 2 to produce linear stress-strain behavior for the collagen fibrils.

Interstitial fluid flow was governed by Darcy’s law, with an isotropic, strain-dependent permeability *k* described by the Holmes–Mow model [64]:

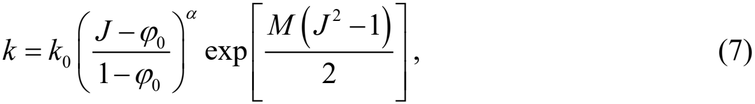

where *J* = det(***F*)** is the volume ratio, *φ*_0_ is the solid volume fraction in the reference configuration, *k*_0_ is the permeability in the reference configuration, *α* is a power-law exponent, and *M* controls the rate of rise of the exponential. *k* decreases as volume is reduced (*J* < 1), and as *J* → φ_0_, *k* → 0.

Material coefficients for undamaged cartilage were either based on published data and tissue composition or optimized against the force-displacement curves from the indentation experiments. The neo-Hookean matrix was assigned *E* = 1.207 MPa and *ν* = 0.1 in all zones, based on biphasic creep indentation of human acetabular and femoral head cartilage [65]. Initial solid volume fractions *φ*_0_ of 0.11, 0.13, and 0.23 were assigned to the superficial, middle, and deep zones, respectively. Values were obtained by averaging a published depth-dependent cartilage composition profile across the model-specific zone thicknesses of 7.2%, 19.0%, and 73.8%, followed by rounding to two decimal places [38, 66]. The increase in *φ*_0_ with tissue depth is consistent with measured water distribution patterns and established zonal organization in bovine articular cartilage [67, 68]. As per our previous study [69], the semi-principal axes of the ellipsoidal fiber distribution were modified for each articular layer to represent the physiological organization of collagen fibrils [70]. Fibrils were oriented tangent to the articular surface in the superficial zone (circular distribution), randomly oriented in the middle zone (spherical distribution), and perpendicular to the subchondral bone in the deep zone (ellipsoidal distribution). The Holmes–Mow exponent *α* = 1.5 for all zones.

Material parameter optimization [71] was used to determine the fiber modulus *ξ* in Eq. (6) and permeability coefficients *k*_0_ and *M* in Eq. (7) so that a single parameter set reproduced the experimental force–time responses for all three loading rates. The optimization used the FE model described above, with fiber damage active, and simulated the complete test at each rate: loading, the 120 s hold, and unloading. The predicted indenter reaction force was multiplied by four to account for quarter symmetry and compared with the experimental mean ± 1 standard deviation (SD) (n = 14 data points per rate). For each rate, the fit was scored as the percentage of experimental time points at which the predicted force fell within ± 1 SD of the experimental mean. The first 10% of each loading ramp was excluded from scoring because the experimental force included the 0.25 N preload, while the model started from zero force. Candidate parameter sets were ranked by their lowest score across the three rates and then by their mean score; peak force and end-of-hold force were also compared with the experimental values. Preliminary simulations with a reduced fiber integration resolution (20 directions) were used to narrow the parameter ranges, and 11 candidate sets spanning *ξ* = 20-35 MPa, *k*_0_ = 0.0024-0.0064 mm^4^/N·s, and *M* = 0-9 were then simulated with the full model at all three rates. The optimized coefficients were *ξ* = 25 MPa, *k*_0_ = 0.0032 mm^4^/N·s (3.2 × 10^−15^ m^4^/N·s), and *M* = 2.

#### 2.6.3 Damage Model for Continuous Fiber Distributions

We sought to understand the relationship between collagen denaturation and mechanical damage to collagen fibrils. Although FEBio contains a well-developed framework for modeling continuum damage [48, 49], including discrete fiber families, it does not support damage to fibers within continuous distributions. Thus, we developed a plugin for FEBio that enables the simulation of damage to fibers in a continuous distribution [54]. The implementation requires the user to specify a damage criterion Ξ(***F***), which determines how fibers are damaged, and a cumulative distribution function (CDF) *f* (Ξ)∈[0,1] that specifies the fraction of allowable damage along a fiber direction as a function of Ξ. The plugin allows the user to select any of the fiber strain energy functions and CDFs already available in FEBio. Since Ξ(***F*** ) must be related to the mechanics of fibers in the distribution, the user must select fiber stretch, fiber strain, or fiber stress. The plugin is freely available in the FEBio Studio Plugin Repository [55] and on GitHub [72].

The largest fiber tensile strain *ε _n_* attained during the loading history was specified as the damage criterion:

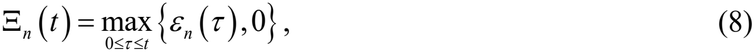

where:

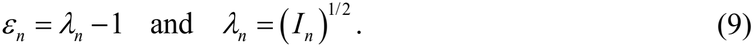

*f* (Ξ*_n_*), which represents the fraction of fibrils along a given direction whose failure threshold has been exceeded, was described by a log-normal CDF:

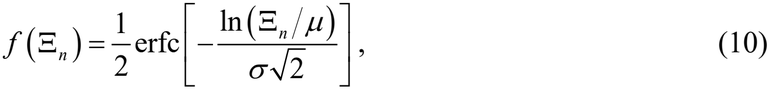

where *μ* is the median of the distribution (the strain *ε _n_* at which *f* (Ξ*_n_* ) = 0.5 ) and *σ* is the standard deviation of the logarithm of the fiber failure strain, which regulates the rate at which damage increases with increasing Ξ*_n_*. The scalar damage variable *D* ∈[0,1] is then:

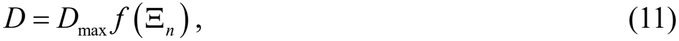

where *D*_max_ is the maximum damage that a fiber can attain. Damage multiplies the strain energy and stress of the fiber along a direction by (1 − *D*), and this is irreversible, so *D* cannot decrease.

Values for *D*_max_, *μ*, and *σ* were selected based on experimental observations of collagen damage at the fibril and tissue scales (Fig. 2). Collagen denaturation, assessed using CHP binding, was demonstrated to occur following the onset of fibril yield in positional tendon fibrils at approximately 24% strain [51]. In tensile testing of bovine articular cartilage, disruption of the superficial collagen fibrillar network was observed at approximately 20–25% strain, with macroscopic tissue failure occurring at approximately 25–30% strain [73]. Based on these observations, the median was set to *μ* = 0.30, such that 50% of the maximum allowable damage was accumulated at 30% fiber strain. A width of *σ* = 0.30 was selected to provide gradual damage accumulation: *D* reaches about 9% of *D*_max_ at 20% strain, 27% at 25% strain, and 83% at 40% strain, so damage initiates within the experimentally observed 20–25% strain range and progressively increases beyond the tissue-failure range. Because mechanically induced collagen damage represented partial rather than complete collagen denaturation, *D*_max_ was limited to 0.40, corresponding to a maximum 40% reduction in the collagen fiber contribution.

**Figure 2:**
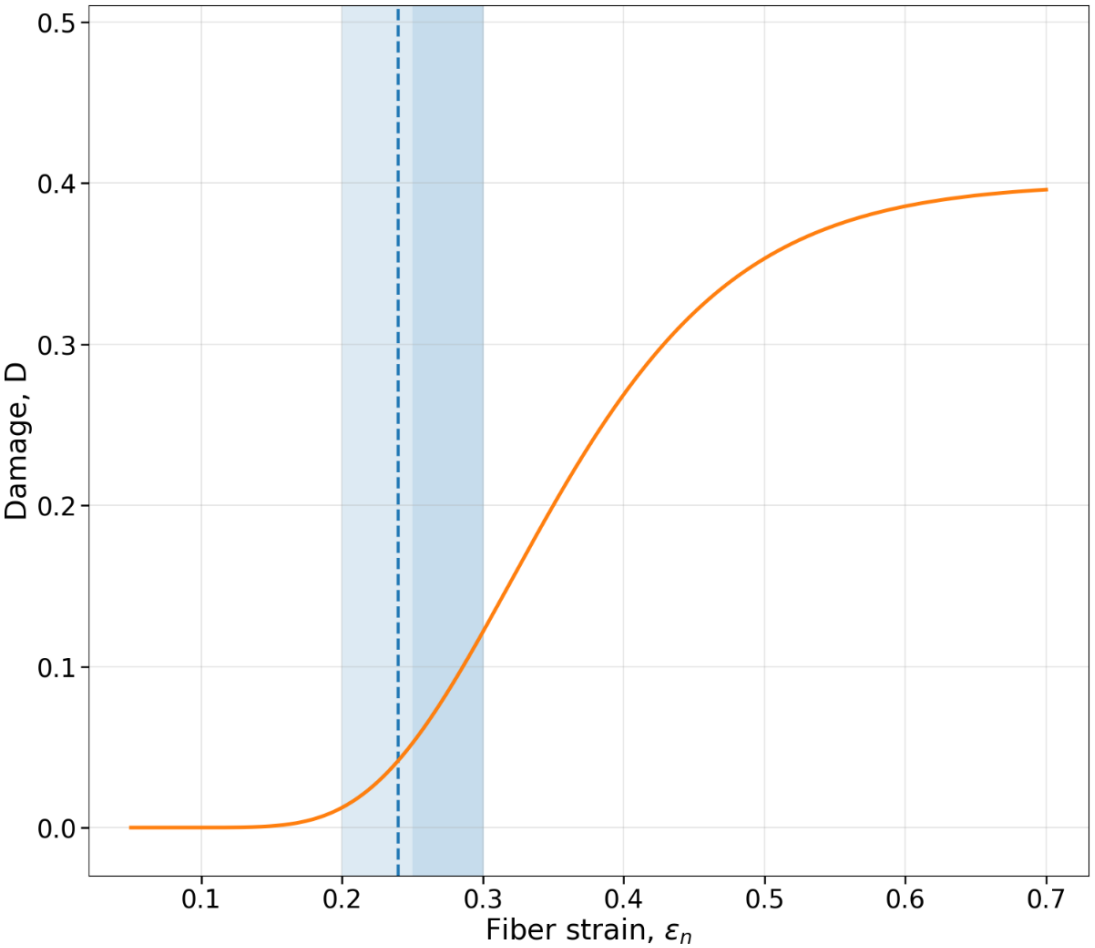
Damage as a function of fiber strain for the parameters used in finite element simulations. Dashed blue line at 24% indicates the onset of collagen denaturation in collagen fibrils reported by Lin et al. [33]. The light blue region (20-25% strain) represents the range of strain over which Sasazaki et al. observed cartilage fibril microfailure. Dark blue regions (25-30% strain) represents gross failure of the 0.8 mm thick samples observed in our experiments.

Each fiber direction carries its own damage value *D*. *D* = 0 denotes intact fibers and *D* = 1 would denote fibers that carry no load, so *D* is the fractional loss of the fibers’ load-bearing contribution; for example, *D* = 0.10 corresponds to a 10% reduction.

With damage in a continuous fiber distribution, each material point contains a distribution of damage mapped onto the unit sphere. Thus, we sought metrics that could be derived from the distribution to interpret the physics and compare with the spatial distribution of collagen denaturation. Damage was quantified as the mean damage among damaged fibers: at each integration point, the density-weighted average of *D* over the fiber directions with nonzero damage (*D* > 10^−12^) was determined from the integration points of each element. This measure is expressed on the same scale as *D*, from 0 (no damage) to *D*_max_ = 0.40, and describes how severely the damaged fibers were damaged. To compare loading rates and to compare with the CHP microplate assay, the element values were volume-weighted over all elements beneath the indenter, defined as the elements within the contact radius at peak load (1.33 mm), through the full cartilage thickness. Damage was evaluated at the end of the hold, with the indenter at full depth.

#### 2.6.4 Boundary Conditions

The articular surface was assumed to be free draining ( *p* = 0 ). The bottom of the cartilage plug was assumed to be bonded to a rigid surface, as in the experiments. The surfaces aligned with the X- and Y-planes of the quarter symmetry model were assigned symmetry boundary conditions. Contact between the articular cartilage surface and the indenter was represented using the “sliding-biphasic” contact algorithm in FEBio [74].

#### 2.6.5 Solution Procedure

FE analysis was performed using FEBio (www.febio.org), which uses a nonlinear incremental-iterative solution strategy based on Newton’s method to solve the weak form of conservation of linear momentum [59]. Numerical evaluation of the integral on the unit sphere in Eqn. (5) used 1795 points. Separate analyses were used to simulate each indentation rate. First, the indenter was displaced to 50% of the cartilage depth at the specified strain rate, then a 2 min hold was simulated, and finally the indenter was raised at the same rate. All simulations were conducted on a computing system equipped with an Intel Xeon Platinum 8360H processor containing 192 CPU cores at 3.00 GHz, using 16 CPU cores. All FE models are publicly available in the FEBio Model Repository [59].

### 2.7 Statistical Analysis

All quantitative data are presented as mean ± SD. All statistical analyses were performed in MATLAB (R2024a, MathWorks, Natick, MA, USA). Statistical comparison of normalized fluorescence values in the microplate assay was performed using a one-way ANOVA followed by Tukey’s post hoc test. For histology quantification, a one-way repeated-measures ANOVA followed by Tukey’s post hoc test was used to determine pairwise differences between cartilage zones. Significance was set at *p* <0.05.

## 3 Results

### 3.1 Compressive Mechanical Overload of Cartilage

Osteochondral plugs harvested from bovine femoral condyles were mounted on a mechanical tester and indented to 50% of their cartilage thickness at a slow (0.002 mm/s), intermediate (0.02 mm/s), or fast (0.2 mm/s) rate. After indentation, the indenter was held at 50% thickness for 2 min before being retracted at the same rate used for loading. The osteochondral plugs had comparable cartilage thickness across all groups (1.24 ± 0.20 mm, 1.29 ± 0.28 mm, and 1.29 ± 0.20 mm for the slow, intermediate, and fast indentation rates, respectively; n = 14 per group). Peak compressive forces increased with loading rate and occurred at the end of the indentation period (Fig. 3). After the 2 min hold period, forces in all groups converged to approximately 3-4 N, indicating comparable equilibrated solid-phase response under stress relaxation across loading rates. Indentation occasionally produced fissures in the articular surface (Fig. 1B, C); this was highly rate-dependent: 93% of plugs indented at the fast rate developed fissures, compared to 14% at the intermediate rate and none at the slow rate. Surface fissuring resulted in a brief drop in force during the loading period (Fig. 3, arrow). Together, these results show that the response of cartilage to compressive overload depends strongly on loading rate: faster loading produced higher peak forces and more frequent surface fissuring, consistent with previous reports [44, 75].

**Figure 3:**
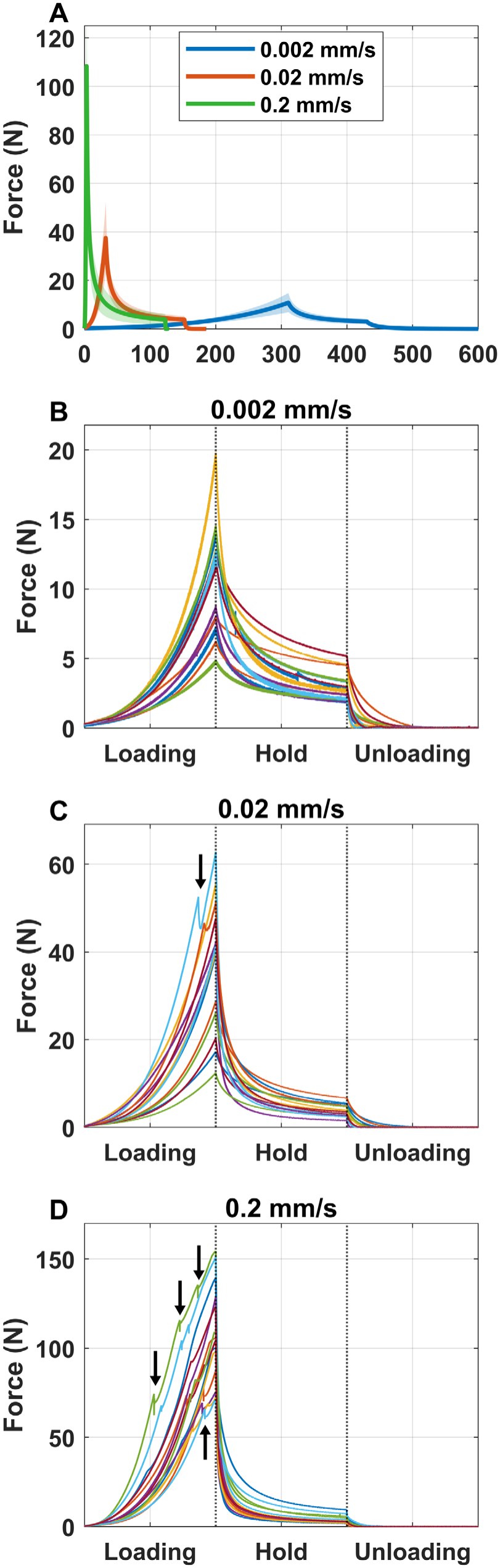
Force vs time curves during the indentation experiment. (A) Experimental average force vs time curves (solid lines) with ±1 SD (shaded regions) for osteochondral plugs indented at 0.002 mm/s (slow), 0.02 mm/s (intermediate), or 0.2 mm/s (fast) indentation rate (n = 14 per group), showing the rate-dependent mechanical response of articular cartilage during compressive loading. Individual force vs normalized time curves for all samples loaded at the (B) 0.002 mm/s (slow), (C) 0.02 mm/s (intermediate), and (D) 0.2 mm/s (fast) indentation rates. Black arrows indicate drops in forces observed during surface fissuring. Loading, hold, and unloading times were equalized to show the force drops during fissuring.

### 3.2 CHP Microplate Assay

We employed our CHP microplate assay [34] to quantify the extent of collagen denaturation in the indented cartilage tissue. Indented cartilage was stained with CF-CHP, homogenized, and the fluorescence of the homogenized tissue was measured and normalized by the fluorescence of heat-denatured cartilage to give a percent of denatured collagen (Fig. 4, colored circles). Unindented control samples exhibited a percent denatured collagen of 5.8 ± 2.3%, which was a background signal; indented groups showed progressively increasing levels of collagen denaturation: 7.7 ± 1.1%, 9.8 ± 1.3%, 15.5 ± 3.1% for the slow, intermediate, and fast groups, respectively. In the FE models, the mean damage among damaged fibers beneath the indenter increased with loading rate in the same order, from 9.4 × 10^−10^ at the slow rate to 4.3 × 10^−5^ at the intermediate rate and 0.013 at the fast rate (Fig. 4, green diamonds; Section 3.4). The model therefore reproduced the rank order of collagen denaturation across loading rates, although the damage it predicted at the slow and intermediate rates was negligible. These results indicated that the extent of collagen damage depends on indentation speed, with faster indentations producing greater collagen unfolding.

**Figure 4:**
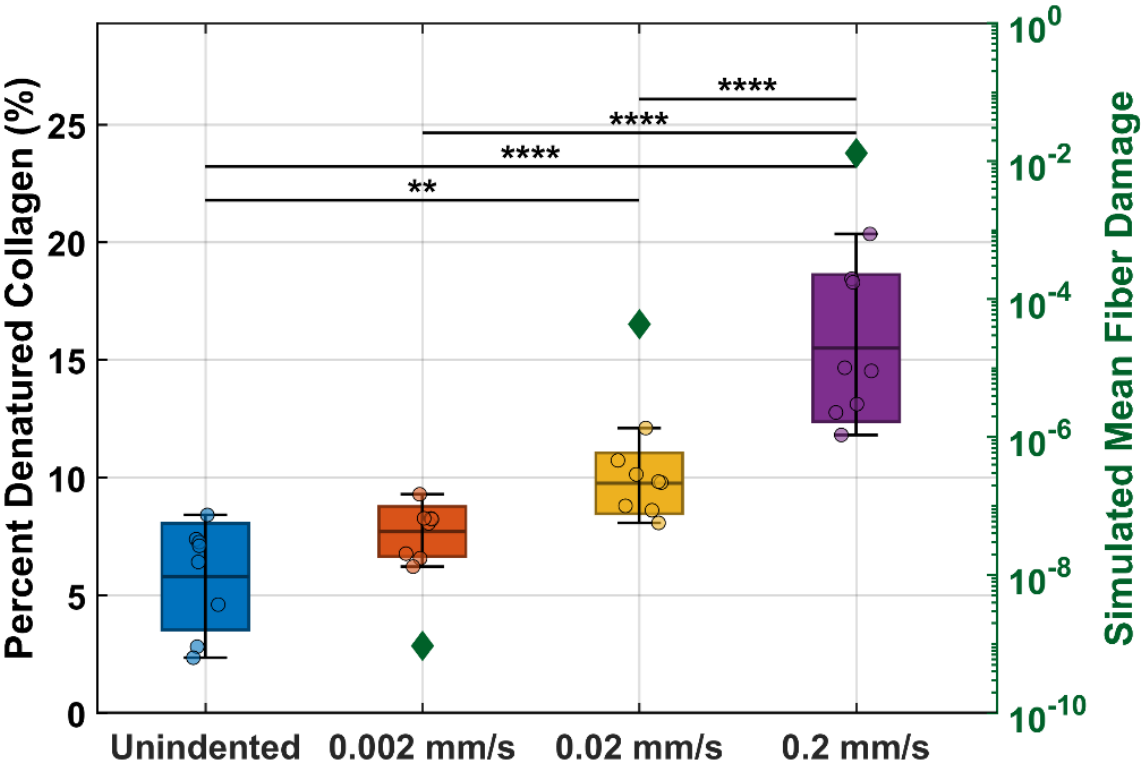
Collagen denaturation after indentation as measured by CHP microplate assay (colored circles: n = 8 per group) and predicted by FE simulations (green diamonds, right axis). Faster loading rates produced significantly greater CHP signal and higher simulated fiber damage, indicating increased collagen denaturation throughout the indented region. In the microplate assay, fluorescence intensity was normalized by the intensity of heat-denatured controls to yield a percent denatured collagen. Simulated damage is the volume-weighted average of the mean damage among damaged fibers over all elements beneath the indenter, through the full cartilage thickness, at the end of the hold; it ranges from 0 (no damage) to 0.40, the maximum damage allowed in the model (see Section 2.6.3). ** indicates p < 0.01, **** indicates p < 0.0001.

### 3.3 Histological and spatial analysis of damage

Indented cartilage was fixed, sectioned, and stained with CF-CHPs to reveal the spatial distribution of collagen denaturation. Cartilage loaded at faster rates exhibited more intense CF-CHP fluorescence (Fig. 5). The CHP signal was localized primarily along the articular surface in the superficial zone and extended deeper into the tissue as indentation rate increased. An increased CHP signal was also observed in the deep zone, but it was lower than in the superficial zone; this deep zone signal was primarily localized near the osteochondral interface (Fig. 5, arrow). Surface fissuring was also evident in tissue sections from the fast group. Heat-denatured positive controls (“Heated” in Fig. 5) showed nearly uniform CHP fluorescence across the full cartilage depth in all samples. This indicates that collagen content and CHP accessibility were similar across zones; therefore, the zonal differences in indented samples reflect differences in denaturation rather than in the amount of collagen present. Samples stained with the scrambled peptide (negative controls) showed no detectable fluorescence under identical imaging conditions, indicating that background signal from nonspecific binding and tissue autofluorescence was negligible.

**Figure 5:**
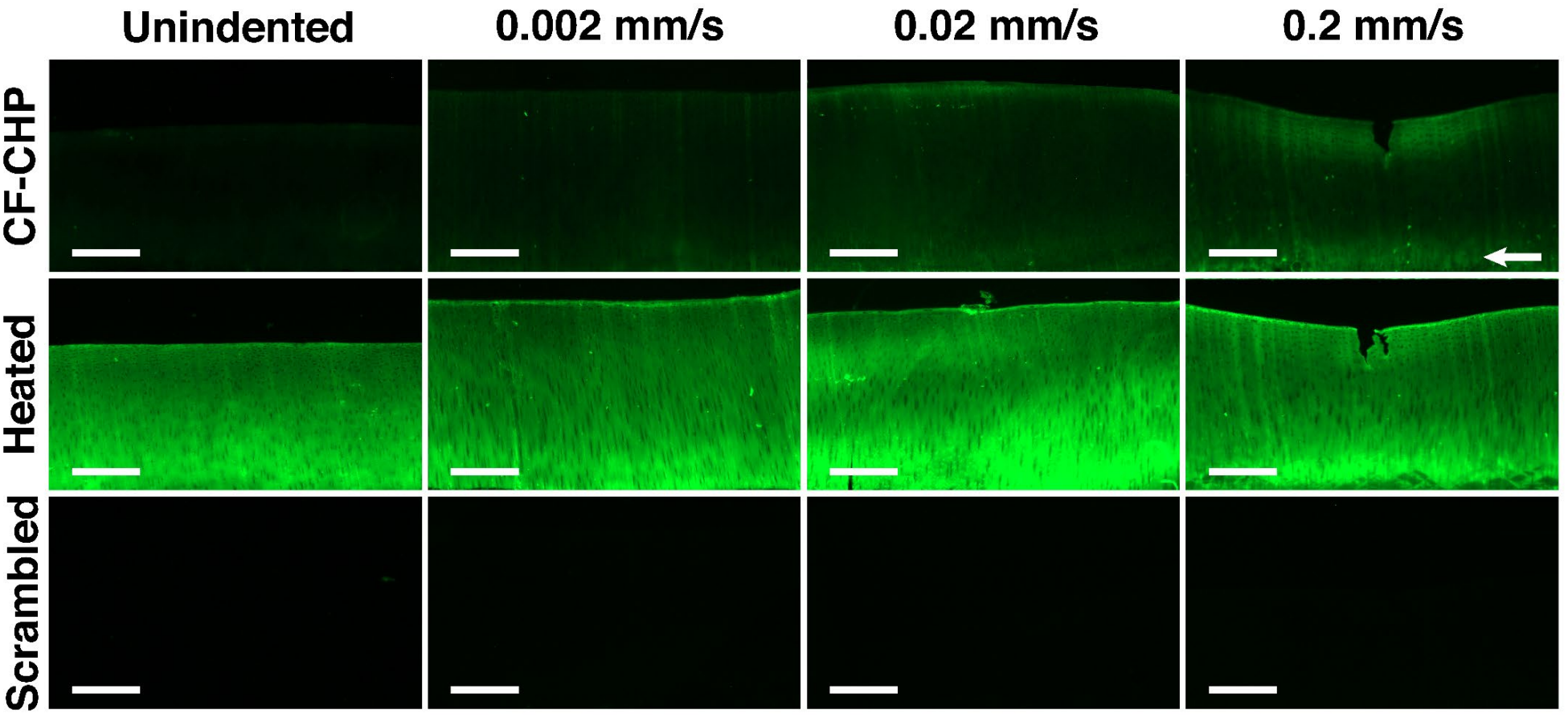
Fluorescence micrographs of histological cross-sections of indented articular cartilage stained with CF-CHPs showing the spatial distribution of collagen denaturation. Faster loading resulted in a more intense CHP signal, particularly at the superficial and middle zones, indicating greater collagen denaturation. Heat-denatured samples (positive controls) showed consistent total collagen content across all cross-sections. Samples stained with the scrambled peptide (negative controls) showed no fluorescence, confirming the absence of nonspecific protein adsorption or autofluorescence. The white arrow indicates high CHP signal near the osteochondral interface. Scale bar: 0.4 mm.

We performed quantitative image analysis to compare the percentage increase in CHP fluorescence in each cartilage zone relative to the adjacent unindented cartilage (Fig. 6). In the fast group, the percent increase in fluorescence was greatest in the superficial zone (83 ± 30%), followed by the middle zone (70 ± 19%); both were significantly greater than the deep zone (22 ± 10%) (Fig. 6A). In the intermediate group, the percentage increase was significantly greater in the superficial zone (40 ± 13%) than in the deep zone (20 ± 5%), while the middle zone exhibited an increase of 22 ± 8% (Fig. 6B). The slow group exhibited increases of 15 ± 7%, 9 ± 8%, and 13 ± 6% in the superficial, middle, and deep zones, respectively, with no significant differences among zones (Fig. 6C). These results demonstrate that compressive overloading of articular cartilage leads to rate-dependent and spatially localized collagen denaturation, with the superficial zone most susceptible to molecular damage under rapid loading, followed by the middle zone. At slower rates, the damage was less and more homogeneous between zones.

**Figure 6:**
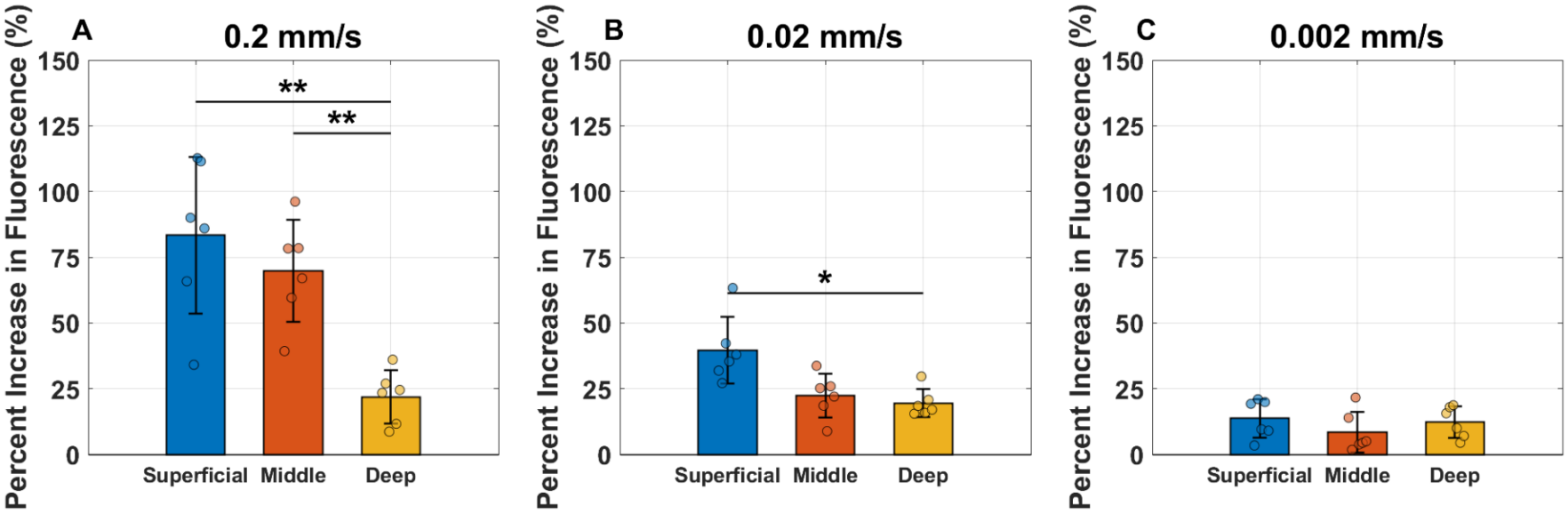
Quantitative analysis of collagen denaturation in CF-CHP-stained histological sections across cartilage zones and indentation rates. Percent increase in fluorescence (n = 6 per group) compared to unindented areas is shown for plugs indented at loading rates of (A) 0.2 mm/s (fast), (B) 0.02 mm/s (intermediate), and (C) 0.002 mm/s (slow). Fast indentation produced greater denaturation in the superficial and middle zones than in the deep zone. Intermediate indentation produced the highest denaturation in the superficial zone. Slow indentation produced low denaturation, with no significant differences among zones. These results demonstrate that collagen damage is both rate-dependent and spatially localized within overloaded cartilage. * indicates p < 0.05, ** indicates p < 0.01.

### 3.4 Finite Element Modeling

To interpret the experimental results, we used FE modeling to predict the location and extent of collagen damage. Because FEBio’s existing damage framework cannot represent damage within a continuous fiber distribution, we developed a plugin that tracks damage separately along each fiber direction of the distribution (Section 2.6.3). The FE model with the new plugin reproduced the rate-dependent increase in indenter force, the timing of peak loading and unloading, and the subsequent relaxation response observed experimentally (Fig. 7). The approximate experimental and simulated peak forces were 11 and 8 N at 0.002 mm/s, 38 and 34 N at 0.02 mm/s, and 108 and 105 N at 0.2 mm/s, respectively. At each loading rate, the simulated peak force fell within the experimental mean ± 1 SD, with the closest agreement observed at the 0.2 mm/s loading rate. Over the whole test, the predicted force fell within the experimental mean ± 1 SD at 80%, 99%, and 96% of the experimental time points at 0.002, 0.02, and 0.2 mm/s, respectively. The largest differences occurred at 0.002 mm/s, where the simulated force was below the experimental mean during loading, partly because the experimental curves include the 0.25 N preload and thus decreased more slowly during unloading.

**Figure 7:**
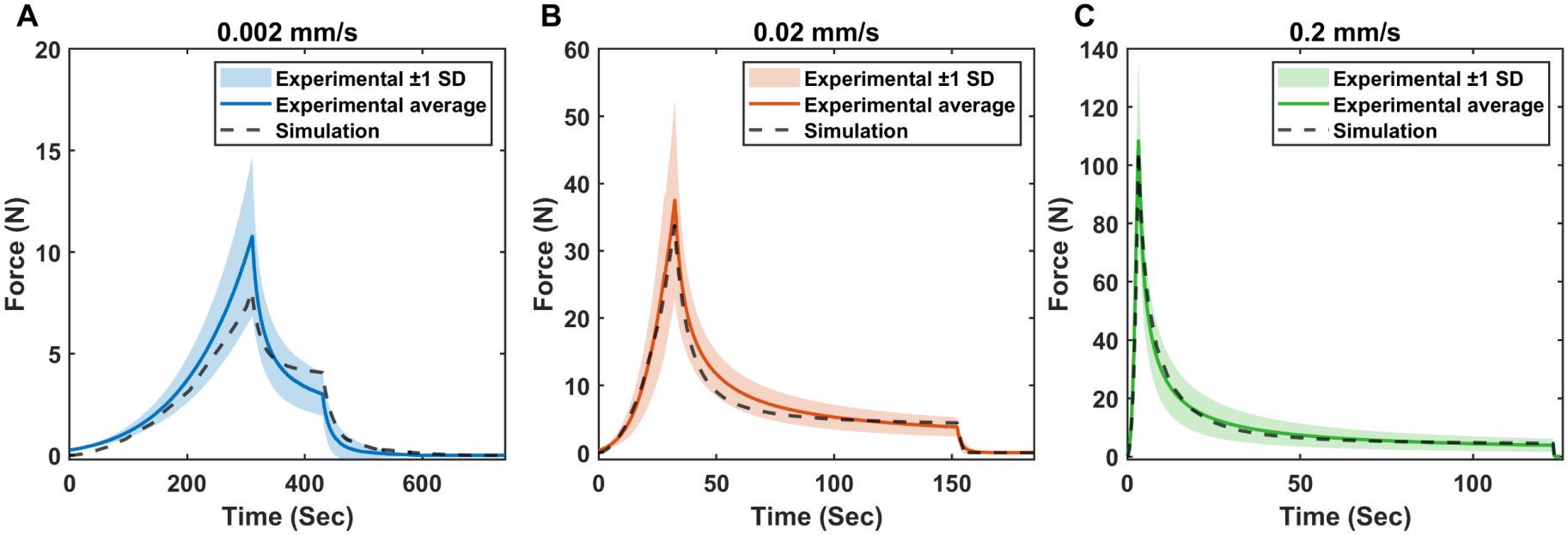
Experimental and FE-predicted force-time responses during cartilage indentation, demonstrating excellent agreement. Indentation was performed at (A) 0.002 mm/s (slow), (B) 0.02 mm/s (intermediate), and (C) 0.2 mm/s (fast). Solid lines show the experimental mean, shaded regions represent ± 1 SD (n = 14), and dashed lines show the corresponding FE predictions (indenter reaction force of the quarter-symmetry model multiplied by four). The experimental curves include the 0.25 N preload.

The spatial distribution of collagen damage predicted by the FE model showed qualitative agreement with CHP histology at the fastest loading rate (Fig. 8). At 0.2 mm/s, the histological sections showed extensive CHP fluorescence and a central fissure beneath the indenter, and the model predicted damage throughout the tissue beneath the contact area, with the mean damage among damaged fibers peaking at 0.11 on the indenter axis, about 0.5 mm below the surface and in line with the fissure. The simulation did not reproduce the signal observed at the osteochondral interface at the 0.2 mm/s loading rate. At 0.002 and 0.02 mm/s, the model predicted negligible damage (peak mean damage among damaged fibers 8 × 10^−8^ and 0.001), whereas CHP fluorescence was weak and sparse at 0.002 mm/s and more evident near the superficial surface at 0.02 mm/s.

**Figure 8:**
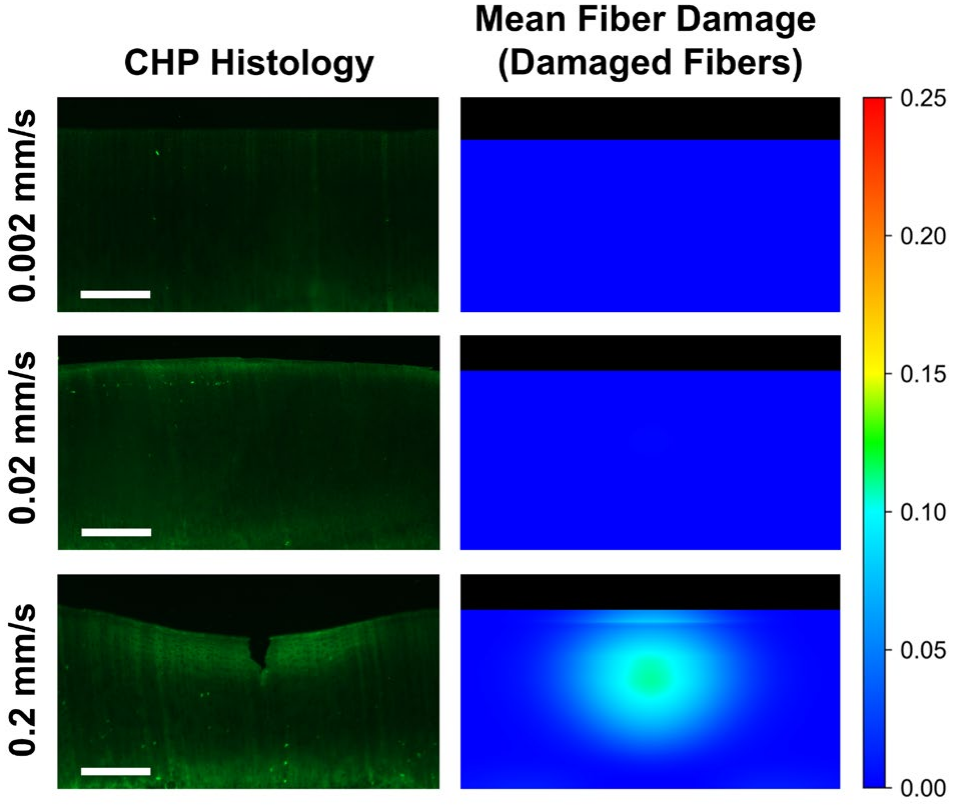
Comparison of experimentally observed collagen damage and FE-predicted fiber damage following cartilage indentation at loading rates of 0.002 (top), 0.02 (middle), and 0.2 mm/s (bottom). The left column shows CHP fluorescence, with green fluorescence indicating collagen denaturation and dark regions indicating little or no detectable damage. The right column shows the FE-predicted mean damage among damaged fibers on the symmetry plane through the indenter axis at the end of the 2 min hold, displayed in the undeformed configuration at the same scale as the histology. The color scale spans 0 (no damage) to 0.25; the maximum damage allowed in the model (*D*_max_) was 0.40. Scale bar: 0.4 mm.

## 4 Discussion

Our findings demonstrate that compressive overload of articular cartilage (Fig. 3) induces collagen damage via triple-helical unfolding (Fig. 4, colored circles), establishing a direct link between mechanical trauma and molecular-level ECM disruption. The microplate assay demonstrated that collagen denaturation increased with indentation rate (Fig. 4); denaturation was spatially heterogeneous under rapid loading conditions, with the highest levels of damage occurring in the superficial and middle zones (Fig. 5 & 6). An increase in CHP signal was also observed near the osteochondral interface (Fig. 5, white arrow in top right panel). The FE results complemented these experimental measurements by reproducing the rate-dependent increase in peak indentation force (Fig. 7) and predicting a corresponding increase in the extent of collagen fiber damage (Fig. 4, green diamonds), which qualitatively matched the CHP histology at the fastest rate (Fig. 8). Simulated damage was negligible at 0.002 and 0.02 mm/s and became widespread beneath the indenter at 0.2 mm/s. This progression was qualitatively consistent with the increase in CHP fluorescence and the greater depth of collagen denaturation observed experimentally at faster loading rates (Fig. 8). Together, these findings support the hypothesis that rapid cartilage compression preferentially loads specific regions of the collagen network, thereby driving collagen unfolding and fiber softening.

The orientation of collagen fibers influences how mechanical loads are transmitted throughout articular cartilage [19]. In the superficial zone, fibers are oriented parallel to the articular surface. Indentation generates in-plane stretching and transverse shear in this zone, due to surface stretching and resistance against swelling pressure, resulting in multiaxial loading conditions that promote molecular damage [1–3, 42, 44, 76, 77]. Middle zone fibers are randomly oriented, allowing them to distribute compressive forces diffusely through the tissue [3, 13, 19]. The deep zone fibers, along with the local high proteoglycan content, retain fluid, resist compression, and anchor and distribute the load onto the subchondral bone [19, 78, 79]. Because the subchondral bone constrains the matrix deformation, the fibers near the osteochondral interface may buckle and crimp under high-speed indentation, leading to greater denaturation at the interface [3, 79, 80], which may explain the increase in CHP intensity at the osteochondral interface (Fig. 5, white arrow in top right panel). Such increased CHP signal near the osteochondral interface could also be explained by elevated shear stresses at the interface as the tissue deforms [80]. These depth-dependent mechanical properties are further amplified by local stress gradients and interstitial fluid pressurization, as explained below, which likely intensified collagen molecular strain during our rapid loading experiments [42, 81].

Articular cartilage is a very fluid-rich tissue, consisting of 70-80% water by wet weight [6, 7]. Cartilage compression leads to pressurization and subsequent dissipation of interstitial fluid, which helps support mechanical loads [42, 82, 83]. However, during high-speed indentation, interstitial fluid cannot dissipate rapidly through the dense matrix, as articular cartilage has low permeability [13, 42, 43, 82–85]. This places tension on the collagen matrix as it resists expansion forces caused by internal fluid flux and pressurization [42, 43, 82, 86], particularly in the superficial zone, where permeability is lowest, while fiber alignment resists lateral expansion and swelling pressure [42, 77, 81, 85, 87]. Under slower indentation conditions, interstitial fluid has more time to flow away from the compression site, reducing the magnitude of fluid-induced tension placed on collagen fibers, thereby limiting collagen denaturation [13, 84]. The increase in simulated fiber damage (Fig. 4) with loading rate was consistent with a biphasic mechanism in which rapid loading limits fluid redistribution and increases loading on the collagen network. Although fluid pressure and fiber stress were not directly compared with CHP fluorescence in our study, the simulated damage distributions showed the same rate-dependent trends observed experimentally (Fig. 8).

The FEBio simulations reproduced the magnitude and temporal profile of the experimental forces across different loading rates (Fig. 7), and the spatial distribution of predicted fiber damage qualitatively corresponded with the CHP histology (Fig. 8). Both experimental and modeling data indicated minimal damage at 0.002 mm/s and the greatest extent of damage at 0.2 mm/s. At 0.02 mm/s, however, CHP histology showed increased superficial denaturation, whereas the model predicted negligible damage. At the fastest rate, the predicted mean damage among damaged fibers peaked on the indenter axis, in line with the histologically observed fissure, although the simulated damage field was smoother and more symmetric than the specimen-specific fluorescence pattern. Histologically observed fissures closely resemble focal lesions commonly observed in arthritic cartilage [88–90]. This agreement at the fastest loading rate supports the use of FEBio modeling to predict spatial patterns of collagen denaturation, highlighting its potential as a computational tool for assessing collagen damage in cartilage under varying mechanical conditions. However, the model underestimated the amount of denaturation. Damage at the two slower rates was negligible, and at 0.02 mm/s only 0.55% of the collagen fibrils in the assayed 4 mm × 4 mm block had exceeded their failure threshold (*D*/*D*_max_), compared with 9.8% denaturation measured by the CHP assay. The largest fiber strains in the model were about 32%, 15%, and 8% at 0.2, 0.02, and 0.002 mm/s, so only the fastest rate reached the 20–25% strains at which the damage law accumulates substantial damage. This suggests that collagen can denature at lower fiber strains than the fibril-yield and tissue-failure strains used to set the damage law, or through mechanisms other than fiber tension, such as compression or shear of the collagen network.

Although this study focused on the mechanical and molecular consequences of compressive overload, the observed collagen denaturation has important biological implications. Mechanical injury to cartilage is known to induce chondrocyte death and disrupt critical cell-matrix interactions that help maintain cartilage homeostasis [16, 21, 91]. Chondrocytes are surrounded by a thin layer of type VI collagen, known as the pericellular matrix (PCM), which helps to dampen the loads placed on the chondrocytes [92, 93]. The PCM is intimately connected to both the cell and the surrounding ECM. It is possible that damage to the surrounding fibrous collagen softens the PCM and reduces the sensitivity of chondrocytes’ mechanotransduction signaling, thereby compromising cellular activity [23, 25]. Many cell-binding sites on fibrillar collagens, including those recognized by integrins and by discoidin domain receptors (DDRs), require an intact triple helix [94]. Mechanically induced denaturation could therefore disrupt normal chondrocyte-matrix signaling and contribute to the onset of cartilage pathology. Following cartilage injury, pro-inflammatory cytokines and MMPs are released from injured or mechanically stressed chondrocytes, further accelerating ECM degradation and amplifying structural weakening and cellular stress [95–98]. Denatured collagen can also expose cryptic sites, such as RGD motifs recognized by αvβ3 integrin that act as pro-inflammatory signals [99]. Unfolded collagen is also more susceptible to proteolysis, and the fragments released during its degradation can stimulate MMP production by chondrocytes [100–102]. These processes illustrate several mechanisms by which mechanical collagen denaturation may contribute to the cascade of progressive matrix breakdown and cell dysfunction that drives cartilage degradation [96, 98, 103].

Our findings should be interpreted in the context of the experimental model with its associated limitations. Bovine osteochondral plugs subjected to a single deep indentation allowed controlled comparison of loading rates, but future studies should examine human cartilage, repeated loading, and less severe loading conditions. In our study, the positions of zonal boundaries were fixed based on literature values to ensure consistency between histology and the FE model; however, sample-specific mapping of collagen orientation using polarized light microscopy or second-harmonic generation microscopy could further refine this analysis. In addition, the FE model used an idealized geometry and a fiber-damage law based on previously reported strain thresholds. The fiber modulus and permeability coefficients were optimized to the experimental force-time data, so the agreement in force partly reflects this calibration, whereas the damage predictions were not fitted. The model also did not include the 0.25 N preload and used the same reference permeability in all zones. Finally, fissure initiation and propagation were not modeled, and the comparison between model predictions and histology was qualitative.

## 5 Conclusions

In this study, we demonstrated that mechanical indentation induces rate-dependent and spatially localized collagen denaturation in articular cartilage. Faster indentation produced significantly greater collagen denaturation, which was concentrated in the superficial zone and extended into the middle zone as the loading rate increased. Denaturation also occurred near the osteochondral interface at the fastest loading rate. These patterns are consistent with localized tensile loading of collagen fibers arising from depth-dependent fiber organization and elevated fluid pressurization during rapid indentation. To complement these findings, we developed an FEBio plugin that models progressive damage in a continuous collagen-fiber distribution and used it to simulate the indentation experiments. The FE model reproduced the experimental force-time response and predicted collagen fiber damage patterns that corresponded with regions of collagen denaturation detected by CHPs at the fastest loading rate. Together, these experimental and computational findings establish a framework for relating injurious loading conditions to molecular collagen damage in articular cartilage. This approach can be used in future studies to identify mechanical conditions that initiate cartilage degeneration and to inform strategies to prevent or mitigate post-traumatic osteoarthritis.

## Acknowledgements

This work was supported by NIH grants #R01AR071358 awarded to S.M.Y. and J.A.W., 2R01GM083925 awarded to J.A.W., and AOSSM Playmaker Award awarded to S.M.Y. Mass spectrometry analyses of the synthesized CHPs were performed at the Mass Spectrometry and Proteomics Core Facility at the University of Utah. We thank Dr. Emma Luke for helping to develop the indentation test protocol.

